# SeqArc: fast and compact FASTQ archiving

**DOI:** 10.64898/2026.11.30.770167

**Authors:** Yuxin Chen, Zijian Zhao, Shengkang Li, Xin Li, Yuxiang Li, Yong Zhang

## Abstract

**Background:** Efficient FASTQ archiving requires high compression ratios and fast compression and decompression. Existing methods often achieve high compression ratios at substantial processing cost, creating a need for tools that combine storage efficiency with rapid processing. Uneven coverage of sequencing workloads in published evaluations further limits assessment of their practical performance.

**Objective:** To develop SeqArc, a lossless FASTQ compressor combining high compression ratios with fast compression and decompression, and evaluate it on a benchmark reflecting the diversity and practical importance of sequencing workloads.

**Methods:** SeqArc codes identifiers, sequences and quality scores separately within parallel record blocks, with optional reference-based sequence compression. Benchmark selection considered public-archive holdings, recent releases and sequencing applications.

**Results:** The benchmark comprises 52 datasets across 8 sequencing technology groups and 91 gzip FASTQ files. SeqArc passed all 52 reference-free and 43 reference-based full-file validation tests. In the common 22-dataset larger short-read comparison, reference-based SeqArc reduced total compressed size by 5.8% relative to reference-based Genozip 13.0.8, with 2.11-fold compression and 1.38-fold decompression speedups and 45.8% less compression CPU time. Reference preparation and storage were excluded. Reference-free SeqArc also achieved the shortest total compression and decompression times on the common larger short-read and long-read cohorts.

**Conclusion:** SeqArc supports efficient FASTQ archiving across short- and long-read workloads, offering fast reference-free processing and additional storage savings with external references. Its combined advantages in compression ratio and processing speed are most pronounced on larger short-read datasets with references.

## 1. Introduction

FASTQ files contain sequencing reads, their identifiers and per-base quality scores. Gzip is routinely used to distribute and retain them, although its general-purpose model does not distinguish these fields [1].

Specialized compressors can reduce storage further. For an archive, compression time affects how quickly new data can be stored, and decompression time affects access to existing data. Compression ratio and both processing times therefore need to be assessed on the kinds of FASTQ files the archive holds.

FASTQ compressors exploit different parts of the data. Fqzcomp codes FASTQ fields separately, and DSRC 2 adds parallel processing [1,2]. SPRING groups similar short reads and constructs a reference from the reads themselves [3]. FQSqueezer uses k-mer statistics, while FastqCA models redundancy within and across reads [4,5]. Genozip can compress FASTQ with an external reference [6], whereas ENANO and CoLoRd focus on long reads [7,8]. Since these methods address different inputs and incur different processing costs, their published results depend on which workloads were tested.

The scope of existing FASTQ evaluations illustrates the problem. Genozip’s 2021 paper tested paired gzip-compressed human HG001/NA12878 Illumina HiSeq exome files totaling 3.6 GB and, in a separate raw-FASTQ comparison, a human whole-genome pair of 2 × 112 GB uncompressed FASTQ generated from a 30× downsampled alignment file [6]. Both represent human Illumina short reads. SPRING evaluated 10 Illumina short-read datasets spanning bacteria, yeast, plants, viral, metagenomic and human material, but its long-read evaluation comprised 2 *E. coli* datasets [3]. ENANO evaluated 8 Nanopore datasets; CoLoRd tested 24 Nanopore or PacBio read sets ranging from 2 to 786 GB [7,8]. These studies provide substantial evidence within their chosen settings, while leaving different combinations of technology, organism, assay and file size unexamined.

Other evaluations broaden different dimensions. Genie’s MPEG-G analysis spans at least 5 sequencing-platform families [9], and zDUR includes single-cell and spatial transcriptomics, metagenomes and whole-genome data [10]. An independent FASTQ compressor benchmark used 82 NovaSeq whole-genome runs from 3 human subjects [11]. The latter provides repeated measurements for one important workload, while a collection spanning several technologies and applications can reveal changes between workloads. Dataset counts alone therefore cannot establish that compression ratio and speed remain balanced across the mix of platforms, assays, organisms and file sizes encountered in an archive. Comparing applicable tools on the same complete inputs is needed to observe those differences directly.

We assembled a FASTQ benchmark for that comparison. Selection considered accumulated public-archive holdings to represent established storage demands, recent releases to capture newer workloads, and research and sequencing-service uses [12]. We chose complete public inputs that varied in sequencing technology, organism, assay and file characteristics, retaining naturally small datasets where those represented the application. The collection contains 52 datasets, 91 prepared gzip FASTQ files and 8 sequencing technology groups, with 16 overlapping application categories. Source identities, selection reasons and preparation are documented at https://github.com/BGIResearch/SeqArc.

We evaluated SeqArc, a lossless FASTQ compressor, on this collection. SeqArc processes record blocks in parallel and codes identifiers, sequences and quality scores separately. Its identifier coder exploits changing fields within recurring layouts, including structured MGI identifiers. For sequences, it either uses a nucleotide context model or codes matches against a supplied reference; an index supports short-read matching, while the long-read route limits alignment work and builds on CoLoRd’s differential coding [8]. A sample of quality scores guides the choice between two lossless coders.

The analysis reports applicable tools on common validated inputs and separates smaller short reads, larger short reads and long reads. SeqArc’s strongest combined result is on larger short reads with external references: it produced smaller archives and compressed and decompressed faster than the evaluated Genozip release. The remaining comparisons show how the size and speed of each tool vary with workload and reference use. The dataset and SeqArc software share the project repository at https://github.com/BGIResearch/SeqArc.

## 2. Materials and Methods

### 2.1. Benchmark dataset construction

We surveyed public sequence-archive metadata to identify workload types worth testing. The survey examined both accumulated holdings and records first made public during the preceding year. Counts of runs and reported bases were assessed separately by assay, sequencing technology, source material and layout: common short assays can contribute many runs, while larger genome or transcript experiments contribute much of the stored sequence. The survey source, retrieval dates, fields and category counts are documented in Supplementary Section S1.

Archive prevalence was combined with evidence from published research and documented sequencing services and deployments. These sources informed which research and applied uses should appear in the collection; they were not converted into performance weights. For each use, candidate public inputs were checked against archive or vendor identity, study description, amount of data relative to the workload, file membership and preparation requirements. We selected examples that varied read length, platform, assay, organism or community, identifier layout, quality representation and reference availability. A dataset is one complete deposited run or declared public vendor output. Paired datasets retain both mates, and one dataset may belong to several application categories. The catalogue gives the specific reason for each selected input.

The selected material includes human genome, transcript, single-cell, spatial and chromatin assays; plant, livestock and aquaculture genomes; microbial, viral and mixed-community inputs; and both short and long reads. The public inputs were selected before the compressor outcomes were analyzed. Small files were retained at their natural size rather than padded or excluded, because the represented assay or source often yields a small file. The published catalogue distinguishes these choices from the broad application types used to motivate them. Results report the selected organisms and assay groups with their file and size counts.

The catalogue lists 90 gzip FASTQ sources and 1 BAM. The BAM source for dataset 6 was converted to a primary-read FASTQ with stored quality scores and then gzip-compressed; the retained preparation record documents a completed export. Every compression test used a prepared gzip FASTQ input, yielding 91 files across the 52 datasets. Short reads are separated for reporting by mean prepared gzip size per file: <0.5 GiB or ≥0.5 GiB, averaging the two mates for a paired dataset. This is a descriptive analysis of natural input size, not a collection admission threshold. Source and preparation records, including the conversion and the exact file inventories, are in Supplementary Section S1.

### 2.2. SeqArc compression

#### 2.2.1. Overall framework

SeqArc divides FASTQ records into blocks that are compressed and decompressed in parallel (Figure 1). Within a block, identifiers, nucleotide sequences, quality scores and read lengths form separate streams. The archive records the information required to reconstruct the original record order and field values. Input gzip is expanded before field coding; decompression writes FASTQ.

**Figure 1.**
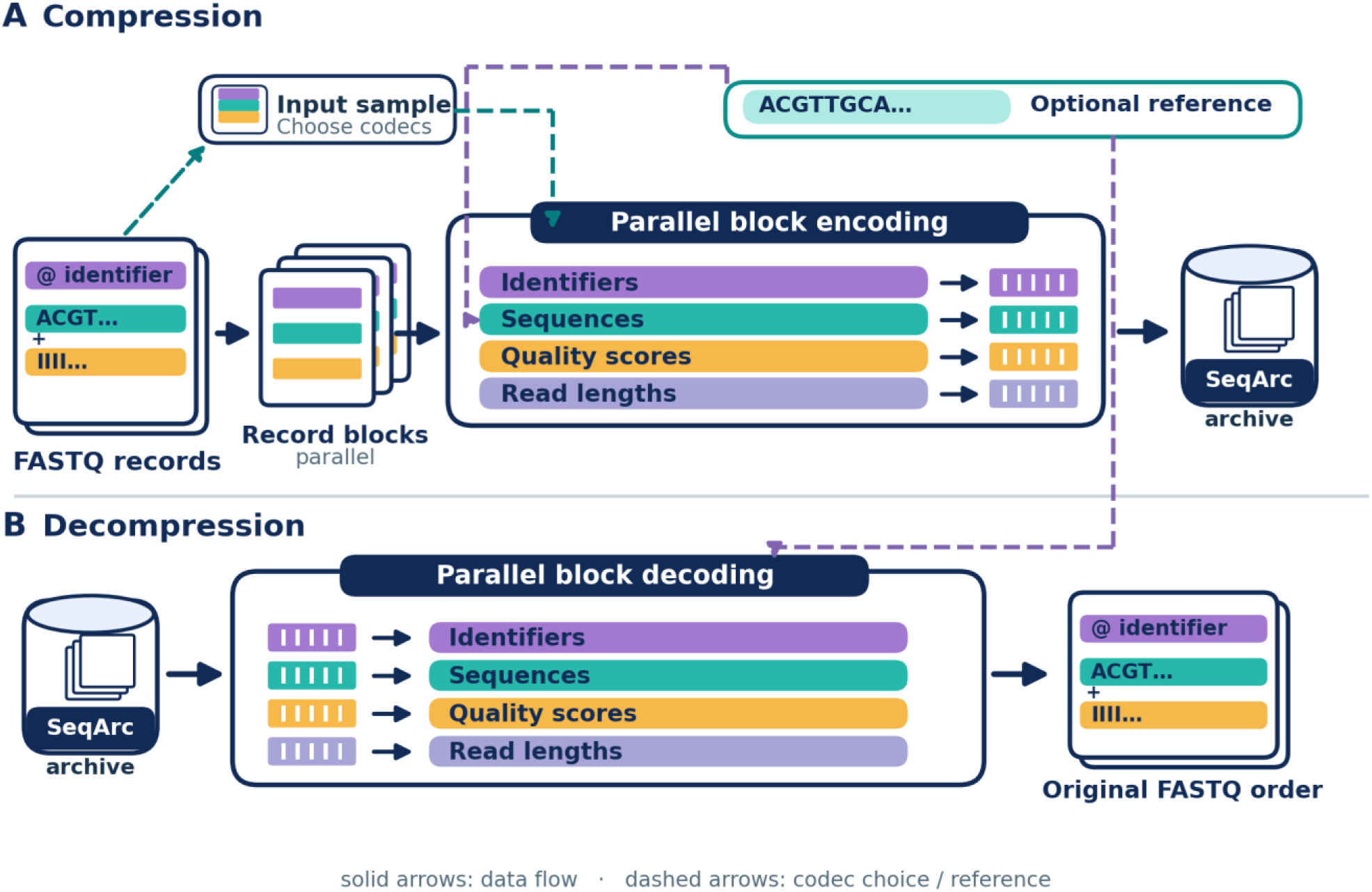
SeqArc compression and decompression workflow. (A) FASTQ records are divided into blocks for parallel field coding. A sample guides file-level choices, while all records enter the archive. Identifier, sequence, quality and read-length information form separate streams; an external reference can support sequence matching. (B) Parallel decoding restores original record order. Reference-based decompression uses the corresponding external sequence. Solid arrows show data flow; dashed arrows distinguish coding selection and reference use.

A sample of complete records guides the file-level identifier representation, the short- or long-read reference-search route when a reference is supplied, and the quality-score coder. Sampled records themselves enter the compressed blocks. A matching read can be represented by its reference position, orientation and sequence differences; one without an accepted match is coded without that reference. The reference bases are not embedded in a reference-based SeqArc archive, so decompression of such an archive requires the same external reference.

#### 2.2.2. Read identifiers

SeqArc represents a recurring identifier layout as fixed text plus changing fields (Figure 2A). Numeric fields can be coded separately as changes from preceding values while their original formatting is retained. A change of layout starts another template. Structured MGI identifiers provide a concrete case: adjacent coordinate fields can vary independently without a separator, so treating the whole changing substring as one value misses their structure. For longer identifiers, SeqArc can select a byte-compression route for the identifier stream.

**Figure 2.**
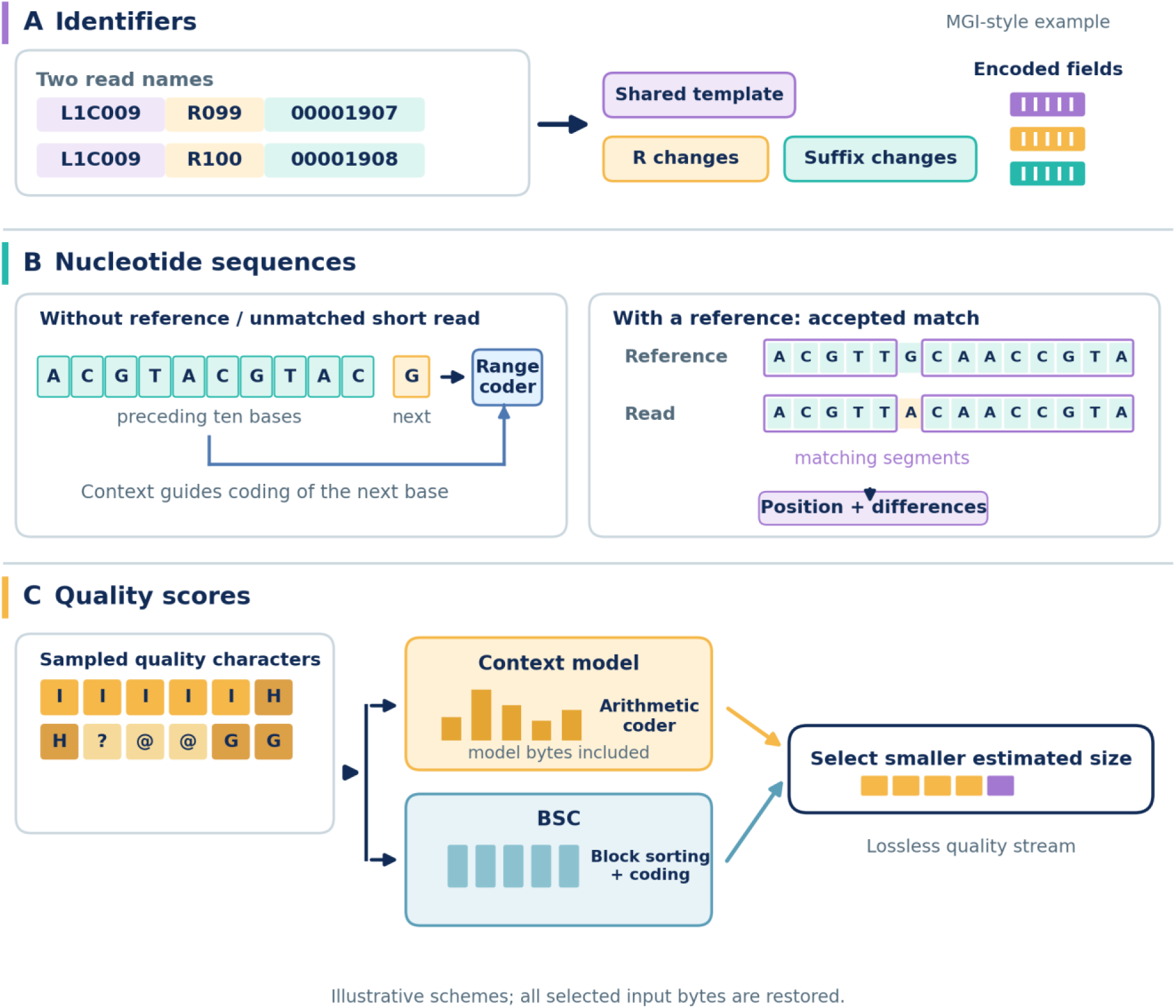
Field-specific compression in SeqArc. (A) Recurring identifier text is shared while numeric fields are coded separately, as illustrated by a structured MGI identifier. (B) Sequence coding uses nucleotide context or, when supplied, an external reference; short and long reads take distinct reference-search routes. (C) A quality sample informs selection between context coding, including model storage, and BSC. Strings and symbols are schematic and do not represent measurements.

#### 2.2.3. Nucleotide sequences

Without an external reference, SeqArc uses an adaptive order-ten nucleotide context model and range coder, preserving non-standard symbols separately (Figure 2B). The context coder also handles short reads for which reference search does not yield an accepted match.

For short reads with a reference, a compact index proposes candidate positions from sequence words. The search favors informative positions and bounds how far repeated candidates are explored. Candidate verification first evaluates base differences; a limited rescue path can recover some matches requiring an insertion or deletion. Accepted reads are encoded by position, orientation and differences, so decoding does not repeat the search.

Long reads require a different balance between finding matches and spending time on alignment. SeqArc selects a promising reference region from shared sequence words, orders matching anchors within it, and restricts subsequent alignment exploration. Unmatched long reads use a separate context-adaptive coder.

#### 2.2.4. Quality scores

SeqArc compresses qualities without quantization (Figure 2C). It selects between a context-based arithmetic coder and the BSC block-sorting compressor using estimates from sampled quality strings. The estimate for context coding includes the trained model’s storage cost. The selected coder and any required model are recorded in the archive, allowing exact reconstruction of the original quality characters.

## 3. Experimental setup

### 3.1. Tools and execution

The evaluation required tools to accept gzip FASTQ directly for compression, archive the whole FASTQ record stream, and restore complete FASTQ for full-file validation. Gzip input represents the archived form normally received by this workflow. Requiring uncompressed FASTQ as output allowed tools with different output options to be compared; the complete records were still checked after decompression. A tool that handles only an extracted field, or lacks native gzip input in the tested workflow, could not enter this whole-file comparison. These criteria define the evaluated tool set.

We evaluated SeqArc, Genozip 13.0.8, SPRING and CoLoRd 1.2.1 on applicable inputs. Genozip 13.0.8 was the latest release the authors could obtain for this study without entering a commercial agreement; later releases were not evaluated. The authors used their latest obtainable SPRING executable, which does not print a version number. SeqArc and Genozip were run with and without supplied references. SPRING did not receive an external reference; CoLoRd was evaluated on long reads. SeqArc and the other reference-based tools were run with the same recorded reference assignment for each dataset. For the human-gut community input, the supplied reference was constructed by concatenating the 4,744 representative-genome .fna files from UHGG v2.0.2. The reference inventory, software fingerprints, retained build-provenance limits, command forms and validation outcomes are given in Supplementary Sections S2–S4.

The tests ran sequentially on a dual Xeon Gold 6442Y machine with approximately 376 GiB memory and Lustre storage. Each command requested 16 threads where the program supported that option; the evaluated CoLoRd decompressor had no explicit thread setting. Paired-end mates were processed independently by every tool. The final protocol allowed 14,400 seconds per file per compression or decompression stage.

Retained earlier-limit and manually terminated exceptions are identified in Supplementary Section S7. All tested reference-based timings include in-command reference loading, but separately prepared references and their storage are outside archive-size and timed-command measurements.

The comparisons answer two related questions. First, the comparisons use identical validated inputs with the same recorded external-reference assignment, or without an external reference for either tool. Second, the practical-options comparisons place reference-based tools alongside reference-free SPRING for both short and long reads. SPRING constructs and stores a reference from its own short reads, while its long-read mode uses BSC. SeqArc can instead use a separately supplied reference whose preparation and storage are not counted in the archive. The two modes and their reference-cost boundary are marked in the Results tables and captions.

### 3.2. Measurements and comparison rules

GNU time recorded elapsed time, user plus system CPU time, and peak resident memory. Reconstructed FASTQ was compared with the complete uncompressed stream obtained from each prepared gzip input by byte count and XXH3-128 digest. Both mates had to pass for a paired dataset to enter a performance comparison. Compression ratio is uncompressed FASTQ bytes divided by archive bytes; gzip-relative ratio is prepared gzip bytes divided by archive bytes. Input and archive bytes and elapsed and CPU times were added across mates. Peak memory for a paired dataset is the larger mate peak, and group summaries use the median of those dataset peaks.

Every tool in a comparison summary uses the same validated dataset cohort named in that row or panel. In Figures 3–5, compression and decompression throughput both use prepared gzip input MiB divided by elapsed seconds. Compression ratios and speeds for a cohort are computed from its summed bytes and elapsed time, rather than by averaging per-dataset ratios. Conditions with mismatches, timeouts or unavailable indices remain in the complete outcome table but receive no imputed performance values. Raw measurements, cohort membership and metric definitions are provided in Supplementary Sections S4–S7.

**Figure 3.**
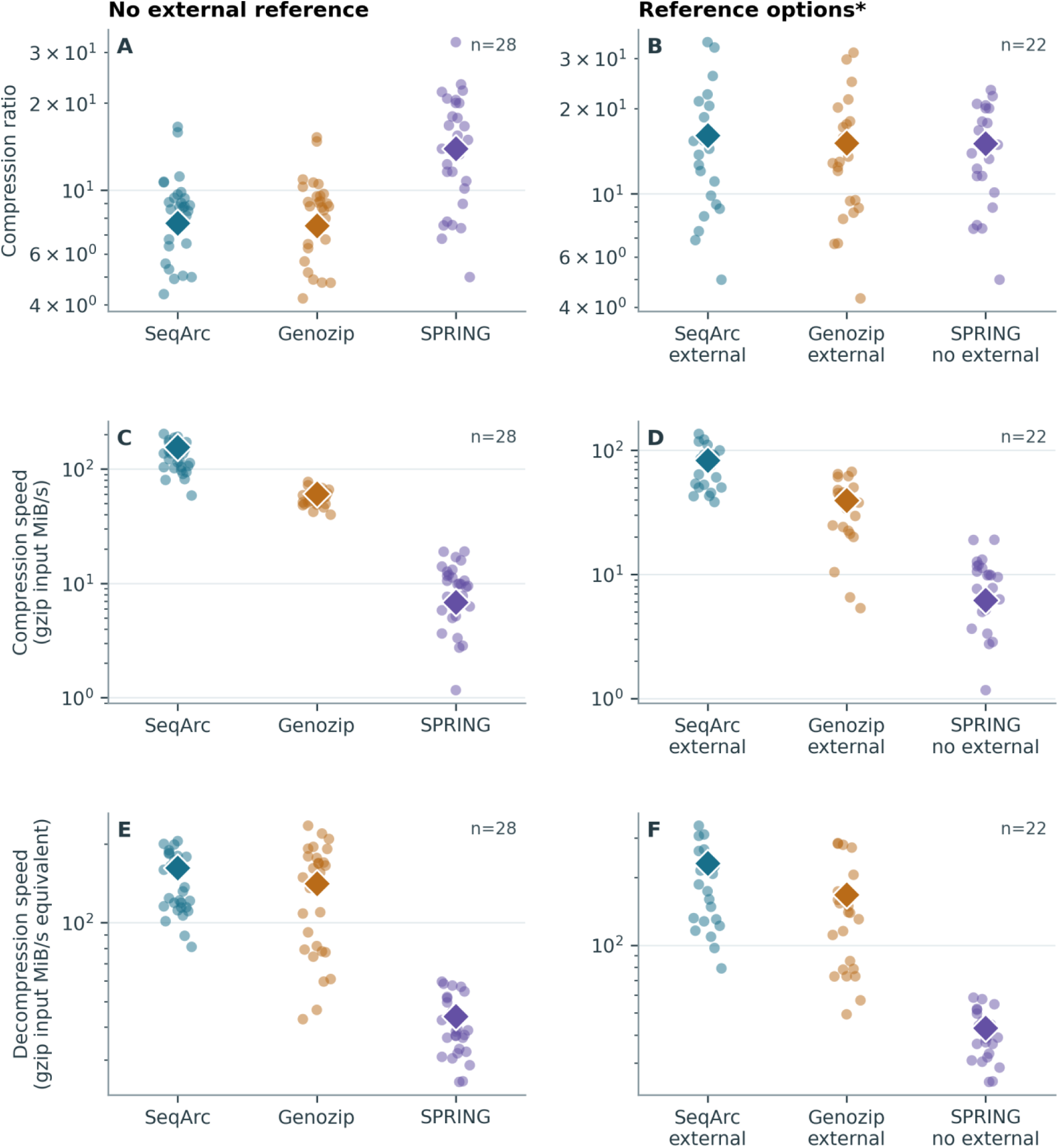
Larger short-read performance across common validated datasets. A, C and E show tools without external references (n=28); B, D and F compare external-reference SeqArc and Genozip with SPRING without an external reference (n=22). The asterisk marks this difference in reference use. A–B show compression ratio, C–D compression throughput and E–F decompression throughput. Throughput uses prepared gzip input MiB divided by elapsed seconds for both operations. Circles represent datasets; diamonds show ratios of the corresponding summed bytes and times. Vertical axes are logarithmic. The size group uses mean prepared gzip size of at least 0.5 GiB per FASTQ file, averaging mates. Each dataset has one recorded measurement per tool and condition.

**Figure 4.**
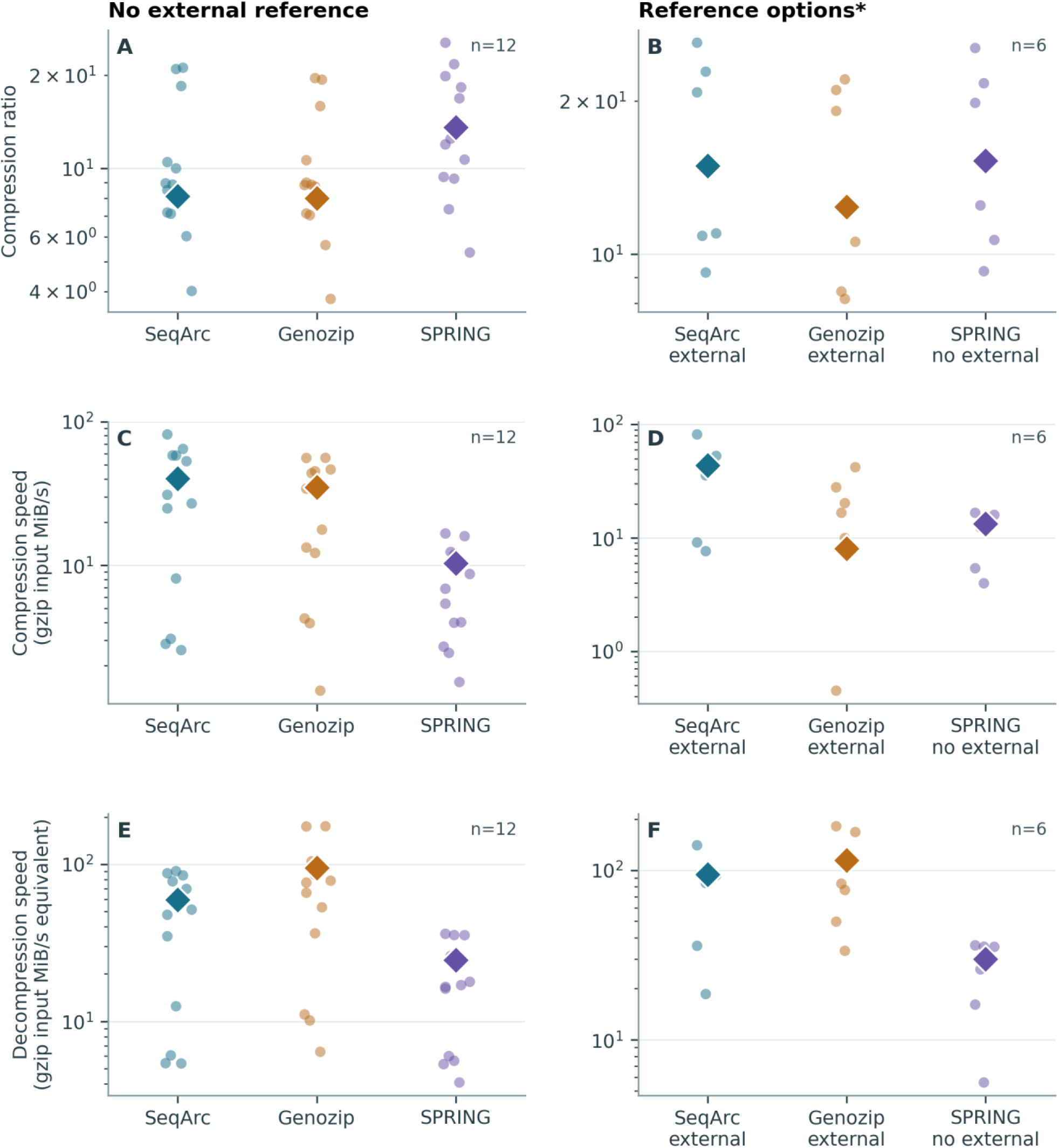
Smaller short-read performance across common validated datasets. Mean prepared gzip size is below 0.5 GiB per FASTQ file. The left column shows reference-free tools (n=12); the right column compares external-reference SeqArc and Genozip with reference-free SPRING (n=6), marked by the asterisk. A–B show compression ratio, C–D compression throughput and E–F decompression throughput. Circles represent individual datasets and diamonds ratios of cohort totals. Throughput uses prepared gzip input MiB per elapsed second for both operations. Vertical axes are logarithmic; each dataset has one recorded measurement per tool and condition.

**Figure 5.**
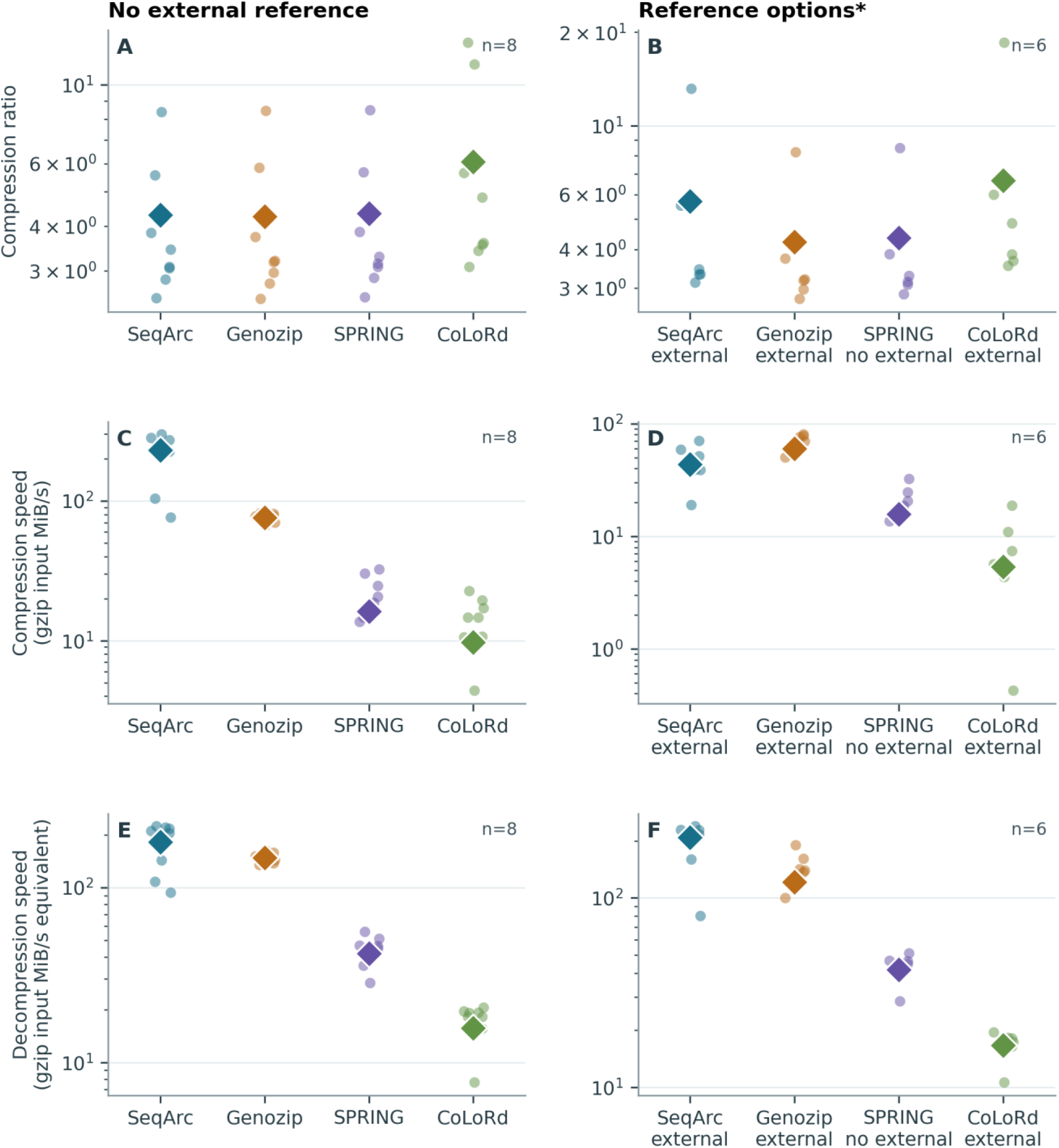
Long-read performance across common validated datasets. The left column shows tools without external references (n=8). The right column compares external-reference SeqArc, Genozip and CoLoRd with SPRING without an external reference (n=6); the asterisk marks this difference in reference use. A–B show compression ratio, C–D compression throughput and E–F decompression throughput. Circles represent datasets and diamonds ratios of cohort totals. Throughput uses prepared gzip input MiB per elapsed second for both operations. Vertical axes are logarithmic; each dataset has one recorded measurement per tool and condition.

## 4. Results

### 4.1. A benchmark spanning sequencing technologies, applications and source organisms

The archive survey used for selection covered 44.22 million runs and 102.71 × 10¹⁵ reported bases; the preceding 12-month release subset contained 5.87 million runs and 23.53 × 10¹⁵ bases [12]. Whole-genome and RNA sequencing represented 37.84% and 37.48% of accumulated bases, whereas amplicon sequencing accounted for 41.52% of runs but 4.66% of bases. These different measures motivated including large genome and transcript files alongside smaller targeted assays. Recent releases also informed technology coverage: DNBSEQ represented 4.56% of accumulated bases and 9.30% of bases first released in the preceding year.

The resulting collection contains 52 datasets, represented by 91 prepared gzip FASTQ files totaling 1,250.62 GiB (Table 1). Its 8 technology groups are Illumina, DNBSEQ, Oxford Nanopore, PacBio, CycloneSEQ, Ion Torrent, Element AVITI and Ultima UG100. Thirty-nine datasets contain paired files and 13 contain a single file. The 16 overlapping application categories encompass genome and transcript sequencing, single-cell and spatial libraries, chromatin and targeted assays, microbial isolates and mixed communities. Thus, technology coverage is accompanied by variation in assay, organism, read structure and input size.

**Table 1.** Composition of the evaluated benchmark.

| **Input group** | **Datasets** | **Gzip FASTQ files** | **Gzip input (GiB)** | **Reference assignments** |
|---|---|---|---|---|
| Short reads, <0.5 GiB per file | 12 | 23 | 3.09 | 8 |
| Short reads, ≥0.5 GiB per file | 31 | 59 | 887.03 | 27 |
| **Input group** | **Datasets** | **Gzip FASTQ files** | **Gzip input (GiB)** | **Reference assignments** |
| Long reads | 9 | 9 | 360.50 | 8 |
| Total | 52 | 91 | 1,250.62 | 43 |

The collection includes 23 human genome or assay datasets. These span whole-genome sequencing on 5 technology groups, exome and targeted amplicon sequencing, bulk and small-RNA sequencing, CITE-seq components, spatial transcriptomics and chromatin assays. Mouse and Arabidopsis inputs add model-organism transcript, chromatin and long-read datasets. Agricultural and other applied uses informed the non-human selections: maize, quinoa, wheat, potato and rice cover crop resequencing, genotyping and epigenomic assays; spruce represents targeted population sequencing; and pig, chicken and whiteleg shrimp represent livestock and aquaculture genomics. Public CHO genome-assembly reads cover a cell lineage used in biopharmaceutical production. The catalogue documents the selected public input and the application rationale separately [12].

Microbial and community inputs add compact genomes, different read structures and variable reference availability. They include yeast, Escherichia coli and Mycobacterium tuberculosis isolates, a SARS-CoV-2 specimen, soil-root fungal ITS and bacterial 16S libraries, freshwater environmental DNA, and food, soil and human-gut communities. A Nanopore community input adds long reads without a single-organism reference. The catalogue provides source identities, organisms or material descriptions, assays and inclusion reasons for every dataset; its 8 community inputs are counted separately from the human genome and assay datasets.

The 12 smaller short-read datasets contribute 23 files and 3.09 GiB, compared with 59 files and 887.03 GiB for the 31 larger short-read datasets. The 9 long-read datasets contribute 360.50 GiB. Keeping complete small libraries preserves workload categories that a minimum-size requirement would omit. Their separate analysis below shows performance differences that contribute little to byte-weighted totals.

Short-read groups use mean prepared gzip size per file, averaging paired-end mates. Counts include the FASTQ exported from 1 public BAM. Organisms, assays, technologies, source files and inclusion reasons are listed in Supplementary Data S2.

### 4.2. Test completion and validation

SeqArc passed full-file decompression validation in all 52 reference-free tests and all 43 reference-based tests (Table 2). Genozip passed 51 and 36 tests, respectively; SPRING passed 49 reference-free tests. CoLoRd passed all 9 reference-free long-read tests and 6 of 8 reference-based tests. Failed validation, compression timeouts or termination, and missing reference indices are retained as distinct outcomes rather than assigned performance values.

**Table 2.** Completion and full-file decompression validation for benchmark conditions.

| **Tool and mode** | **Planned tests** | **Validated tests** | **Other outcomes** |
|---|---|---|---|
| SeqArc, reference-free | 52 | 52 | None |
| SeqArc, reference-based | 43 | 43 | None |
| Genozip, reference-free | 52 | 51 | 1 output size/hash mismatch |
| Genozip, reference-based | 43 | 36 | 1 mismatch; 2 compression timeouts; 1 terminated; 3 unavailable indices |
| SPRING, reference-free | 52 | 49 | 3 compression timeouts |
| CoLoRd, reference-free | 9 | 9 | None |
| CoLoRd, reference-based | 8 | 6 | 2 compression timeouts |

Each test denotes one dataset, tool and reference condition; both mates must pass for paired-end datasets. The final time limit was four hours for compression and four hours for decompression of each FASTQ file.

Retained earlier time limits and a manually terminated run are identified in Supplementary Section S7. The table contains 259 planned outcomes.

Table 1 counts all selected inputs, whereas Tables 3–5 summarize datasets validated by every tool shown in a panel. The common cohorts contain 28 and 22 larger short-read datasets, 12 and 6 smaller short-read datasets, and 8 and 6 long-read datasets in panels A and B, respectively. Panel B also requires an assigned reference.

**Table 3.** Absolute performance on larger short-read datasets. Compression ratio = summed uncompressed FASTQ bytes / summed archive bytes. All tools within a panel use the same validated datasets; paired-end mates are summed. Times are total elapsed time over the panel’s datasets. Panel B uses external references for SeqArc and Genozip; SPRING receives no external reference. The panels use different validated cohorts and are not a before-and-after reference comparison. Higher compression ratios mean greater size reduction; lower times mean faster processing.

| **A. No external reference (n=28)** |  |  |  |  |
| **Tool** | **Archive (GiB)** | **Compression ratio** | **Compression elapsed (h)** | **Decompression elapsed (h)** |
|---|---|---|---|---|
| SeqArc | 275.56 | 7.69 | 0.83 | 0.80 |
| Genozip | 281.83 | 7.52 | 2.13 | 0.92 |
| SPRING | 152.60 | 13.89 | 18.97 | 2.96 |
| **B. External-reference tools and SPRING (n=22)** |  |  |  |  |
| **Tool** | **Archive (GiB)** | **Compression ratio** | **Compression elapsed (h)** | **Decompression elapsed (h)** |
| SeqArc + reference | 112.42 | 16.05 | 1.27 | 0.46 |
| Genozip + reference | 119.39 | 15.11 | 2.67 | 0.63 |
| SPRING | 120.07 | 15.03 | 17.00 | 2.46 |

**Table 4.** Absolute performance on smaller short-read datasets. Compression ratio = summed uncompressed FASTQ bytes / summed archive bytes. All tools within a panel use the same validated datasets; paired-end mates are summed. Times are total elapsed time over the panel’s datasets. Panel B uses external references for SeqArc and Genozip; SPRING receives no external reference. The panels use different validated cohorts and are not a before-and-after reference comparison. Higher compression ratios mean greater size reduction; lower times mean faster processing.

| **A. No external reference (n=12)** |  |  |  |  |
| **Tool** | **Archive (GiB)** | **Compression ratio** | **Compression elapsed (s)** | **Decompression elapsed (s)** |
|---|---|---|---|---|
| SeqArc | 1.71 | 8.12 | 78.43 | 53.31 |
| Genozip | 1.74 | 7.99 | 90.02 | 33.28 |
| SPRING | 1.03 | 13.55 | 306.11 | 128.58 |
| **B. External-reference tools and SPRING (n=6)** |  |  |  |  |
| **Tool** | **Archive (GiB)** | **Compression ratio** | **Compression elapsed (s)** | **Decompression elapsed (s)** |
| SeqArc + reference | 0.72 | 14.92 | 56.43 | 26.01 |
| Genozip + reference | 0.87 | 12.37 | 305.51 | 21.52 |
| SPRING | 0.71 | 15.25 | 184.51 | 82.28 |

**Table 5.** Absolute performance on long-read datasets. Compression ratio = summed uncompressed FASTQ bytes / summed archive bytes. All tools within a panel use the same validated datasets; paired-end mates are summed. Times are total elapsed time over the panel’s datasets. Panel B uses external references for SeqArc, Genozip and CoLoRd; SPRING receives no external reference. The panels use different validated cohorts and are not a before-and-after reference comparison. Higher compression ratios mean greater size reduction; lower times mean faster processing.

| **A. No external reference (n=8)** |  |  |  |  |
| **Tool** | **Archive (GiB)** | **Compression ratio** | **Compression elapsed (h)** | **Decompression elapsed (h)** |
|---|---|---|---|---|
| SeqArc | 180.87 | 4.31 | 0.29 | 0.37 |
| Genozip | 182.84 | 4.26 | 0.89 | 0.46 |
| SPRING | 179.32 | 4.35 | 4.19 | 1.63 |
| CoLoRd | 128.27 | 6.08 | 6.97 | 4.34 |
| **B. External-reference tools and SPRING (n=6)** |  |  |  |  |
| **Tool** | **Archive (GiB)** | **Compression ratio** | **Compression elapsed (h)** | **Decompression elapsed (h)** |
| SeqArc + reference | 115.22 | 5.71 | 1.31 | 0.28 |
| Genozip + reference | 155.57 | 4.23 | 0.95 | 0.47 |
| SPRING | 151.12 | 4.35 | 3.61 | 1.37 |
| CoLoRd + reference | 98.83 | 6.66 | 10.66 | 3.43 |

This allows direct comparison of absolute values while keeping unsuccessful tests visible in Table 2. Complete per-dataset measurements and wider pairwise comparisons remain in the supplement. Reference-free and external-reference options are labeled separately; SPRING is also shown alongside external-reference tools as a practical short-read compression alternative.

### 4.3. Larger short-read datasets

Across the 28 larger short-read datasets validated by all three tools without external references, SeqArc and Genozip produced archives of 275.56 and 281.83 GiB, respectively, while SPRING produced 152.60 GiB (Table 3A). SeqArc completed compression in 0.83 h and decompression in 0.80 h, compared with 2.13 and

0.92 h for Genozip and 18.97 and 2.96 h for SPRING. Thus SPRING achieved the highest compression ratio without an external reference, while SeqArc completed both operations fastest on this common input set.

External-reference SeqArc combined the smallest total archive with the shortest compression and decompression times in the 22-dataset comparison (Table 3B). The 1,804.37 GiB of uncompressed FASTQ yielded 112.42 GiB of SeqArc archives, 119.39 GiB with Genozip and 120.07 GiB with reference-free SPRING. Compression ratios were 16.05, 15.11 and 15.03, respectively. SeqArc compressed the inputs in 1.27 h and decompressed them in 0.46 h; Genozip required 2.67 and 0.63 h, and SPRING required 17.00 and 2.46 h. SeqArc produced smaller archives on 16 of these 22 datasets than Genozip and on 13 than SPRING. Figure 3 shows the dataset-level distributions underlying these totals.

Among the 23 larger short-read datasets validated by reference-based SeqArc and Genozip, SPRING did not complete dataset 33, leaving 22 datasets for the common comparison of the three tools. The 23-dataset SeqArc–Genozip comparison is reported separately in the supplementary pairwise results. It retains the same overall ordering: SeqArc archives total 191.89 GiB and Genozip archives 208.94 GiB, with shorter SeqArc compression and decompression times. These broader pairwise results are kept separate from the common 22-dataset table.

### 4.4. Smaller short-read datasets

The 12 smaller short-read datasets show a different pattern (Table 4). Without references, SeqArc compressed the inputs in 78.43 s, Genozip in 90.02 s and SPRING in 306.11 s. SeqArc and Genozip archives were similar in size, at 1.71 and 1.74 GiB, compared with 1.03 GiB for SPRING. Genozip decompressed the inputs fastest, taking 33.28 s, followed by SeqArc at 53.31 s and SPRING at 128.58 s.

On the 6 common datasets with external-reference options, SeqArc compressed in 56.43 s, compared with 305.51 s for Genozip and 184.51 s for SPRING. SeqArc and SPRING archive sizes were close, at 0.72 and 0.71 GiB; their compression ratios were 14.92 and 15.25. Genozip had the lowest observed decompression time, at 21.52 s versus 26.01 s for SeqArc and 82.28 s for SPRING. Figure 4 shows the variation across these small inputs. Their separate presentation makes SeqArc’s compression-speed advantage and slower decompression relative to Genozip visible without being dominated by larger files.

### 4.5. Long-read datasets

CoLoRd produced the smallest archives in both long-read comparisons (Table 5). On the 8 datasets validated by all four tools without references, its archives totaled 128.27 GiB, compared with 180.87 GiB for SeqArc, 182.84 GiB for Genozip and 179.32 GiB for SPRING. SeqArc compressed these inputs in 0.29 h and decompressed them in 0.37 h. The corresponding times were 0.89 and 0.46 h for Genozip, 4.19 and 1.63 h for SPRING, and 6.97 and 4.34 h for CoLoRd. SeqArc therefore provided the fastest processing with an archive size close to Genozip and SPRING on this input set.

On the 6 datasets shared by the reference-based tools and SPRING, CoLoRd archives totaled 98.83 GiB and SeqArc archives 115.22 GiB, compared with 155.57 GiB for Genozip and 151.12 GiB for SPRING. SeqArc’s compression ratio was 5.71, between CoLoRd’s 6.66 and Genozip’s 4.23. Genozip completed compression fastest at 0.95 h, followed by SeqArc at 1.31 h, SPRING at 3.61 h and CoLoRd at 10.66 h. SeqArc decompressed fastest at 0.28 h, compared with 0.47, 1.37 and 3.43 h, respectively. The per-dataset results are shown in Figure 5; comparisons using the additional datasets completed by individual tool pairs remain in the supplement.

### 4.6. CPU time and memory

On the 22 larger short-read datasets with external-reference options, total compression CPU time was 18.08 h for SeqArc, 33.38 h for Genozip and 202.82 h for SPRING. Decompression CPU time was 6.66, 8.23 and 22.28 h, respectively. SeqArc’s shorter elapsed times were therefore accompanied by less processor work on this cohort. Median peak memory was 5.24, 4.44 and 5.84 GiB for compression and 3.52, 1.92 and 6.23 GiB for decompression. SeqArc used more peak memory than Genozip and less than SPRING. Absolute CPU and memory measurements for every common cohort are reported in Supplementary Section S5 and Figures S1–S3.

Without references, long-read compression used 4.40 CPU h for SeqArc, 11.13 h for Genozip, 25.42 h for SPRING and 91.99 h for CoLoRd on the common 8-dataset set. Median peak compression memory was 2.79, 1.91, 17.42 and 10.14 GiB, respectively. With references on the common 6-dataset set, SeqArc compression used 18.40 CPU h and 8.81 GiB median peak memory, compared with 9.13 CPU h and 2.00 GiB for Genozip; these measurements accompany SeqArc’s higher compression ratio in Table 5B.

Elapsed time and CPU work differed most clearly for long-read decompression. Without references, SeqArc decompressed the common 8 datasets in 0.37 h and CoLoRd in 4.34 h, while their total CPU times were much closer, at 5.91 and 6.31 h. The evaluated CoLoRd decompressor had no explicit thread option. Its lower concurrent CPU use therefore contributes to the elapsed-time difference, which is substantially larger than the difference in total processor work.

## 5. Discussion

The benchmark makes the choice of FASTQ workloads part of the evaluation rather than leaving it implicit. Accumulated archives, recent public releases and application evidence contribute different information to that choice. The resulting collection combines large genome and transcript libraries with targeted, single-cell, chromatin and community inputs, and extends organism coverage to agricultural and industrially relevant material. Recording why these inputs were selected makes the collection useful beyond this particular compressor comparison: future tools can be evaluated on the same files while their coverage and preparation remain inspectable.

SeqArc’s strongest combined result is reference-based compression of larger short-read datasets. It produced the smallest total archive and completed both compression and decompression fastest among the options evaluated on the common 22-dataset cohort. Its lower CPU time relative to both Genozip and SPRING strengthens the practical result: the elapsed-time advantage does not depend solely on performing more processor work concurrently. In collections of assembled genomes, MBGC2 uses exact matches to identify longer regions that can be encoded together despite local differences [13]. For short FASTQ reads, SeqArc uses a compact index to find candidate positions in an external reference and limits the search at repetitive positions. Parallel blocks allow that work and subsequent decoding to use multiple cores. The measurements establish the performance of the complete tool rather than an isolated contribution from any one component.

SPRING is informative in this comparison because its short-read algorithm builds and stores a reference from the input itself. It therefore offers high compression without an externally supplied genome. SeqArc’s external-reference option achieved a slightly higher pooled compression ratio on the larger short-read cohort while requiring much less processing time. These are practical choices with different reference dependencies: a SeqArc reference-based archive requires the external reference for decompression, and the present archive sizes exclude that separately stored resource. The comparison is consequently useful for choosing an archiving workflow, while the reference-free results show performance when that resource is unavailable.

The small-input and long-read results identify where tool choice remains workload-dependent. Genozip decompressed the smaller short-read datasets faster, and CoLoRd produced the smallest long-read archives. SeqArc’s long-read route emphasizes region selection and constrained alignment. The complete tool processed these inputs quickly, while CoLoRd retained the compression-ratio advantage. The observed CPU and memory measurements help distinguish that behavior from concurrency effects. Keeping complete small inputs and reporting absolute measurements for every tool makes these differences visible alongside the larger short-read result.

The evaluation used the stated software releases, one hardware setting, independently encoded mates and one planned measurement per condition. It does not characterize paired-mate joint coding or run-to-run variability. Genozip 13.0.8 reflects the release accessible to the authors for this study, rather than a comparison against subsequent commercial releases. Reference preparation and storage were excluded from the measured command costs, and the supplement records limits in historical software and reference-asset provenance.

These conditions define the scope of the reported performance. The documented inputs, commands and outcomes support further comparisons, while unresolved software and reference provenance limit exact replication of some conditions.

## 6. Conclusion

We provide a documented FASTQ benchmark that connects workload selection to public-archive prevalence, recent additions and research and applied uses. Evaluation on this collection identifies SeqArc as a fast lossless compressor with particularly strong combined compression and processing performance on larger short-read datasets with references. The public input catalogue and complete per-tool results provide a basis for comparing FASTQ archiving across diverse sequencing workloads.

## Author Contributions

Y.C. conducted the investigation, conceived the research framework, formulated the format standards, designed the core algorithms, and developed the system prototype; Z.Z. was responsible for software development and routine maintenance, and participated in the algorithm design; S.L. carried out software acceleration and performance optimization, and undertook project management tasks; Y.Z. initiated the research project and took charge of overall supervision and strategic steering.

## Data and Software Availability

The benchmark dataset catalogue, public input download links, preparation instructions, performance results and execution logs are available at https://github.com/BGIResearch/SeqArc. SeqArc decompressor and reference-index builder binaries for Linux, complete example archives and checksums are available in release v4.0.0. The repository includes instructions for downloading the required reference assemblies and verifying decompressed example files. The SeqArc compressor is available by trial application at https://tools.dcs.cloud/.

