## Supplementary Material for "SeqArc: fast and compact FASTQ archiving"

This supplement describes the benchmark inputs, reference assignments, execution protocol and additional results. The accompanying SeqArc_supplementary_data_v5.xlsx gives the dataset and file records, selected test outcomes and per-dataset comparisons. The public project repository provides the source catalogue, prepared-input information, results and execution logs; access details are given after S7.

**Guide to the supplementary data.** This guide maps the sections below to the relevant workbook sheets. Definitions and provenance are recorded in the workbook; individual rows and complete numeric results remain in the workbook and public TSV tables.

| Section | Workbook sheets | Contents |
| --- | --- | --- |
| S1–S2 | S2_Coverage, S2_Datasets, S2_Files, S2_References | Dataset selection, public sources, prepared files and executed reference assignments |
| S3 | Definitions, S3_Protocol, S3_Software, S3_Commands, S3_Runs | Metric definitions, protocol, tested binaries, command forms and selected file-level runs |
| S4 | S4_Coverage, S4_Results; V9_CohortMembership, V9_CohortPoints, V9_CohortSummary, V9_PerDatasetWide | Outcomes and common-dataset comparisons |
| S5 | S5_PrimaryPairs, S5_PrimarySummary; V9_CohortPoints, V9_CohortSummary | Validated pairwise comparisons and resource measurements |
| S6 | S6_Components, S6_ModePairs, S6_PrimarySummary, S6_NativeFields, S6_Availability | SeqArc streams, matched reference modes and native fields reported by other tools |
| S7 | S7_Exceptions | Unsuccessful selected tests and their recorded reasons |

### S1. Dataset selection and prepared inputs

#### Selection and source identity

The selection survey used public sequence-archive metadata retrieved on 9 October 2026. It compared accumulated records first released before 1 October 2026 with records first released during the preceding 12 months, from 1 October 2025 through 30 September 2026. The recent subset is part of the accumulated collection. Run counts, reported bases and known studies describe different aspects of workload prevalence; first-public-release dates do not establish when sequencing was performed.

Archive patterns informed a purposive collection of research and applied sequencing workloads. Published studies and documented sequencing services or deployments helped identify uses not represented by a single archive category. Candidate inputs were checked for public identity, study description, data amount relevant to the intended workload and complete file membership. Paired runs retained both mates. These sources guided coverage; they were not converted into weights for performance summaries.

The source catalogue snapshot was version 1.2.0; its revision is recorded in the public dataset documentation and workbook provenance. The final collection has 52 public input units across 16 overlapping application categories. The coverage sheet lists membership; category counts must not be added as disjoint totals. The dataset and file sheets give the selected run or vendor-output identity, biological material, technology, assay, inclusion reason, public source URL and preparation record. The full input collection is retrieved from its public source archives; the project repository distributes selected examples as SeqArc archives.

Primary archive metadata support the reported run identity for 50 datasets. For datasets 40 and 41, the ENA fields for scientific name and taxon are blank; experiment titles support their descriptions as tomato-rhizosphere fungal ITS and bacterial 16S communities, respectively. They are not treated as single-species samples. For dataset 8 (CNR1409093), a saved CNGB primary response links the selected run to human HG002 whole-genome sequencing on G400-ER; its publisher MD5 and exact CNGB-object read count are unavailable.

#### Preparation and size groups

The original catalogue lists 90 gzip FASTQ sources and one BAM source. Dataset 6 was exported from the public BAM with SAMtools 1.22 name sorting and primary-read FASTQ output retaining stored quality scores, then compressed with pigz 2.8 -n -6. The prepared FASTQ has 8,346,242 reads and 307,720,012,900 uncompressed bytes; its gzip file has 109,657,909,859 bytes. SHA-256 checks and a gzip round trip are recorded. BAM alignment tags are omitted from the FASTQ export, and name sorting determines the prepared read order.

After this export, the benchmark contains 91 gzip FASTQ files totaling 1,342,847,197,703 bytes (1,250.624 GiB). 39 datasets have two files and 13 have one. The 8 technology groups comprise 31 Illumina, 9 DNBSEQ, 5 Oxford Nanopore, 3 PacBio and one each CycloneSEQ, Ion Torrent, Element AVITI and Ultima UG100 datasets. 12 smaller short-read datasets contain 23 files (3.088 GiB), 31 larger short-read datasets contain 59 files (887.033 GiB), and 9 long-read datasets contain 9 files (360.502 GiB). Short reads are split at mean prepared gzip size of 0.5 GiB per file, averaging mates of a paired dataset. This boundary organizes reporting of naturally different file sizes; it was not a criterion for selecting datasets.

### S2. Reference assignments and preparation

The 43 reference-based SeqArc dataset tests comprise 74 file-level runs. Each selected dataset has one recorded external-reference assignment in the benchmark analysis; dataset 36, a human CUT&RUN run, used GRCh38. The reference sheet identifies the executed assignment and the corresponding proposal from the later catalogue. The catalogue is a record of dataset selection, while the executed assignment is the reference to use when interpreting a completed benchmark run.

For 31 of the 43 referenced datasets, the executed task accession label differs from a later catalogue proposal: 30 have different nonempty proposal sets, and dataset 50 adds the UHGG FASTA used in execution. Most differences involve assembly version, accession prefix or cultivar/strain within a species. They do not imply that 31 tests used a reference from the wrong species. Two mouse task labels state GCF_000001635.24, but the available GRCm38.fa header and an earlier dated source check identify GRCm38.p6. Other differences include GRCh38.p13 versus a later p14 proposal, a Chenghua pig sample with a Duroc reference, and Renan wheat in place of a later Chinese Spring proposal. The reference sheet retains the recorded task labels and these qualifications separately.

For dataset 50, the author concatenated all 4,744 representative-genome .fna files from [UHGG v2.0.2](https://www.ebi.ac.uk/metagenomics/api/v1/genome-catalogues/human-gut-v2-0-2?format=api) to form the reference FASTA. Its recorded benchmark FASTA size is 11,623,270,217 bytes. No historical assembly receipt survives for that combined file. Seven compressed source FASTAs have dated checksum receipts, but the available records do not connect every prepared FASTA and tool-specific index to a digest from the benchmark run. Genozip used separately prepared reference archives; matching basenames do not establish that their bases were byte-identical to SeqArc’s FASTAs. Reference acquisition, index building and separate reference storage are excluded from the reported cost; reference loading inside a timed command is included.

### S3. Execution protocol, validation and metrics

#### Tool eligibility and machine

A tool entered the full-FASTQ comparison if it could compress gzip FASTQ directly and restore complete FASTQ records. Decompression could write plain FASTQ. A program that accepted only uncompressed FASTQ for compression or compressed only one FASTQ field did not meet this workflow. Tests ran sequentially on a machine with two Intel Xeon Gold 6442Y processors, 48 physical cores, 96 hardware threads, approximately 376 GiB RAM and Lustre storage. Commands requested 16 threads when supported; the evaluated CoLoRd decompressor had no explicit thread setting. Mates were compressed and decompressed independently. Operating-system caches were not explicitly cleared.

The tools were the benchmark SeqArc build, recorded as version 4.0.0 in the run configuration; Genozip 13.0.8; SPRING; and CoLoRd 1.2.1. Genozip 13.0.8 was the latest release the authors could obtain without a commercial agreement. The tested SPRING executable did not report a version number. CoLoRd used the available ONT, PacBio HiFi or PacBio raw-read preset as appropriate, and the ONT preset for CycloneSEQ; original identifiers and qualities were retained. The software sheet records executable identities, while the commands and runs sheets distinguish intended variants from the file-level commands actually selected for analysis.

The inspected SeqArc source snapshot declares version 4.0.0, but retained build records do not conclusively connect that snapshot to the tested executable. Therefore, the benchmark identifies the binary separately; constants inferred from source are not treated as independently verified settings of a benchmark run.

**Supplementary Table S1. Main command forms.** The commands sheet gives dataset-specific references and presets. INPUT, ARCHIVE and OUTPUT denote paths in the recorded tasks.

| Tool | Compression | Decompression |
| --- | --- | --- |
| SeqArc | compress -t 16 -i INPUT -o ARCHIVE; add -r FASTA when used | decompress --type 1 -t 16 -i ARCHIVE -o OUTPUT; add -r FASTA when required |
| Genozip | genozip -@ 16 INPUT -o ARCHIVE; add --reference GENOZIP_REF when used | genounzip -@ 16 ARCHIVE -o OUTPUT; use the corresponding reference archive |
| SPRING | spring -c -g -t 16 -i INPUT -o ARCHIVE -w WORK; recorded long-read option | spring -d -t 16 -i ARCHIVE -o OUTPUT -w WORK; recorded mode option |
| CoLoRd | Technology preset, -q org -i org -t 16; add -G FASTA when used | colord decompress; add -G FASTA when required; no explicit thread option |

#### Validation, time limits and measurements

There was one planned run per file, tool and reference choice. Selected unsuccessful Genozip tasks were retried; the chosen final outcome replaced, rather than added to, the earlier attempt. The runs sheet links the selected status to its command and output record, including partial-mate outcomes. The final protocol allowed 14,400 seconds per FASTQ file for compression and separately for decompression. S7 identifies selected outcomes that used earlier limits or were manually terminated.

GNU time recorded elapsed seconds, user and system CPU seconds and peak resident memory (RSS). Timing includes gzip handling, file I/O and reference loading within the command. Independent reference preparation and output validation are outside the timed command. Restored FASTQ was compared with the complete uncompressed stream from the prepared gzip input by byte count and XXH3-128 digest. Both mates had to match for a paired dataset to pass. The evaluated inputs use uppercase nucleotide symbols, a consistent DNA or RNA alphabet and a uniform separator-line convention; validation covers these files.

Let U be uncompressed FASTQ bytes, G prepared gzip input bytes and A archive bytes. Compression ratio is U/A; gzip-relative compression ratio is G/A. Compression and decompression throughput both use prepared gzip input size in MiB divided by elapsed seconds; neither uses restored FASTQ output bytes. For a paired dataset, input and archive bytes and elapsed and CPU times are summed across mates; peak RSS is the larger mate peak. For a cohort, ratios and speedups use the corresponding totals across identical validated inputs, rather than means of per-dataset ratios. Reported cohort peak memory is the median of dataset peaks. CPU time is user plus system seconds; mean occupied cores are CPU time divided by elapsed time after summing mates.

### S4. Outcomes and common-dataset comparisons

The selected analysis contains 259 planned dataset/tool/reference tests. Of these, 246 passed complete FASTQ validation and 13 had an unsuccessful or unavailable-index outcome. SeqArc passed all 52 reference-free and all 43 reference-based tests. Other tools’ outcomes, including unsuccessful tests, appear in the outcomes sheet; S7 describes the 13 exceptional cases. No completion time, archive size or comparison score is imputed for an unsuccessful test.

Common-dataset panels require every tool shown to have a validated result for each dataset. The reference-free comparisons use tools without an external reference. The reference-options comparisons place tools using their recorded external reference alongside SPRING without one. For short reads, SPRING constructs a reference from its input; for long reads it uses BSC. These comparisons therefore show archiving options with different reference dependencies. The reference-free and reference-options cohorts differ and cannot be subtracted to estimate the effect of adding a reference. The cohort sheets give membership, per-dataset observations and absolute summed measurements; the main manuscript displays the corresponding compression ratio and throughput figures and tables.

**Supplementary Table S2. Common validated cohorts used in the main comparison figures.** Within each comparison column, the named tools share a validated dataset set. The two columns can contain different datasets; exact IDs are in the cohort-membership sheet.

| Input group | No external reference: tools and datasets | Reference options: tools and datasets |
| --- | --- | --- |
| Smaller short reads | SeqArc, Genozip, SPRING; 12 datasets | SeqArc + reference, Genozip + reference, SPRING without external reference; 6 datasets |
| Larger short reads | SeqArc, Genozip, SPRING; 28 datasets | SeqArc + reference, Genozip + reference, SPRING without external reference; 22 datasets |
| Long reads | SeqArc, Genozip, SPRING, CoLoRd; 8 datasets | SeqArc + reference, Genozip + reference, CoLoRd + reference, SPRING without external reference; 6 datasets |

The per-dataset wide sheet also retains validated observations outside these common all-tool panels. The outcomes sheet retains all planned tests, including mismatches, timeouts and unavailable indices, so eligibility for each comparison can be checked without treating missing measurements as zero.

### S5. Additional comparisons and resource use

#### Validated pairwise comparisons

The pairwise sheet contains 235 validated dataset-level comparisons: 151 between tools under the same reference condition, 43 between SeqArc modes with and without an external reference, and 41 comparing reference-based SeqArc with reference-free SPRING. The last group describes different practical archive options. Each comparison uses only datasets validated by both named methods. Its dataset count can exceed the common all-tool cohort in S4; pairwise and all-tool summaries must therefore retain their respective input sets.

**Supplementary Table S3. Dataset counts for selected pairwise comparisons.** Full pairwise archive sizes, ratios, elapsed and CPU times, throughput, memory, dataset IDs and relative columns appear in the pairwise summary sheet.

| Input group | Comparator | Reference condition | Datasets |
| --- | --- | --- | --- |
| Smaller short reads | Genozip | Both without reference | 12 |
| Smaller short reads | SPRING | Both without reference | 12 |
| Smaller short reads | Genozip | Same recorded reference assignment | 6 |
| Smaller short reads | SPRING | SeqArc external reference; SPRING none | 8 |
| Larger short reads | Genozip | Both without reference | 31 |
| Larger short reads | SPRING | Both without reference | 28 |
| Larger short reads | Genozip | Same recorded reference assignment | 23 |
| Larger short reads | SPRING | SeqArc external reference; SPRING none | 25 |
| Long reads | Genozip | Both without reference | 8 |
| Long reads | SPRING | Both without reference | 9 |
| Long reads | CoLoRd | Both without reference | 9 |
| Long reads | Genozip | Same recorded reference assignment | 7 |
| Long reads | CoLoRd | Same recorded reference assignment | 6 |
| Long reads | SPRING | SeqArc external reference; SPRING none | 8 |

The pairwise summary reports archive-size change as 100 × (SeqArc archive bytes / comparator archive bytes − 1), so a negative value means SeqArc produced fewer bytes. Elapsed-time speedup is comparator elapsed time / SeqArc elapsed time, so values above one mean SeqArc was faster. Pairwise comparisons between SeqArc modes hold the tested compressor and dataset fixed but change reference availability; they do not isolate the effect of an individual indexing method or include separate reference preparation cost.

#### CPU time and peak memory

Supplementary Figures S1–S3 report CPU use and peak RSS for the six all-tool cohorts in S4. Each figure follows the corresponding main compression-ratio and throughput figure. CPU cost is user-plus-system seconds per GiB of prepared gzip input. The diamond in a CPU panel is total CPU seconds divided by total prepared gzip GiB for that cohort; the memory diamond is the median of dataset peak RSS values. Memory peaks are never added.

The single-run design and caches that were not explicitly cleared limit inference from small timing differences. No repeated-run uncertainty or thread-scaling curve was measured. These conditions matter when comparing near-equal elapsed times; the complete recorded CPU and memory values remain available in the cohort and pairwise sheets.

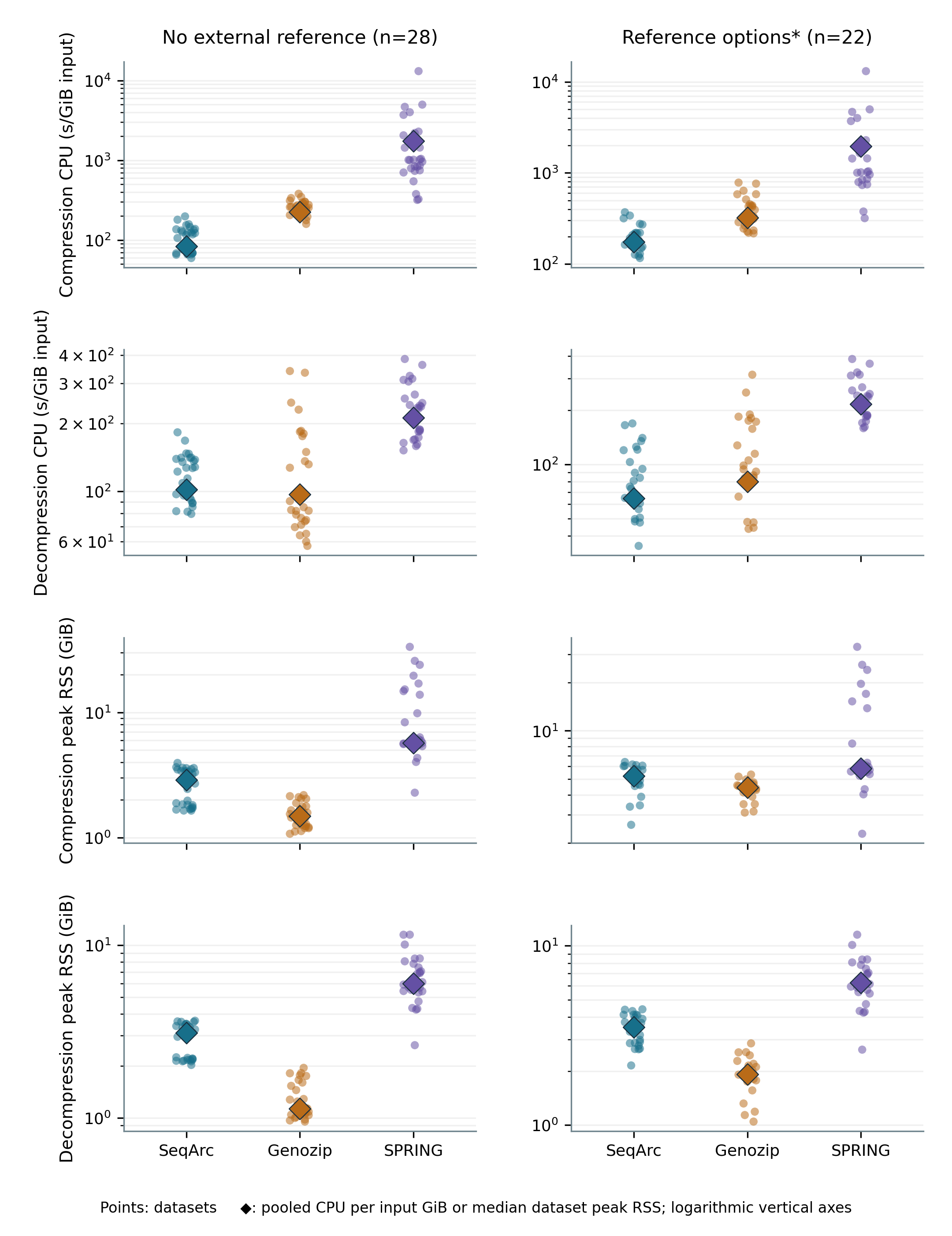

**Supplementary Figure S1. CPU cost and peak memory on larger short-read datasets.** The left column shows no-external-reference SeqArc, Genozip and SPRING on 28 common datasets; the right compares external-reference SeqArc and Genozip with reference-free SPRING on 22 common datasets. From top to bottom, panels show compression and decompression CPU cost (seconds per GiB of prepared gzip input), then compression and decompression peak RSS. Circles are datasets; diamonds are cohort CPU/GiB or median RSS as defined above. Axes are logarithmic. Columns contain different datasets, and the asterisk marks the difference in reference use.

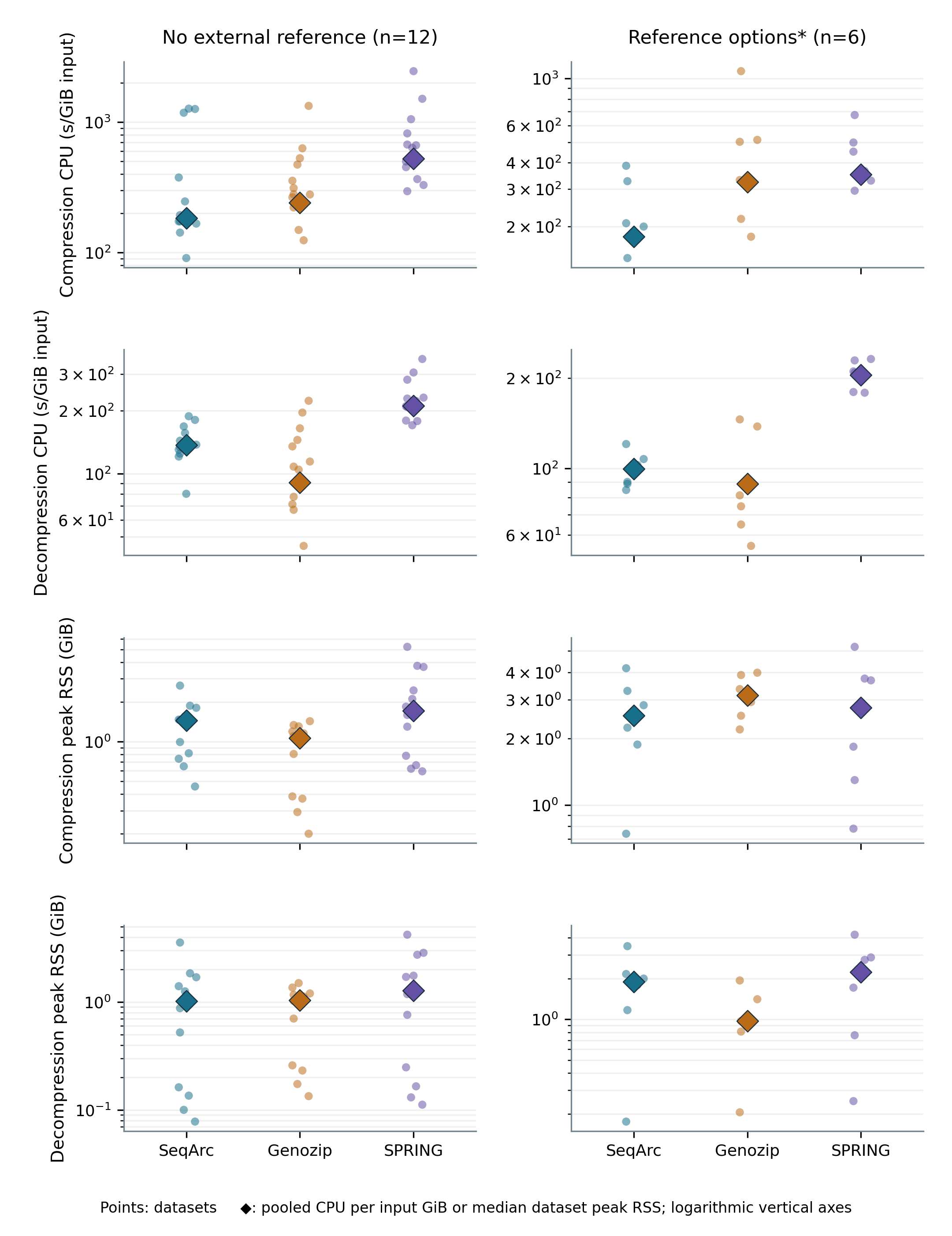

**Supplementary Figure S2. CPU cost and peak memory on smaller short-read datasets.** The panels and units follow Figure S1. The no-external-reference cohort has 12 datasets; the separate reference-options cohort has 6. Only SeqArc and Genozip receive external references in the right column. Each circle denotes a complete dataset, not an individual mate or repeat.

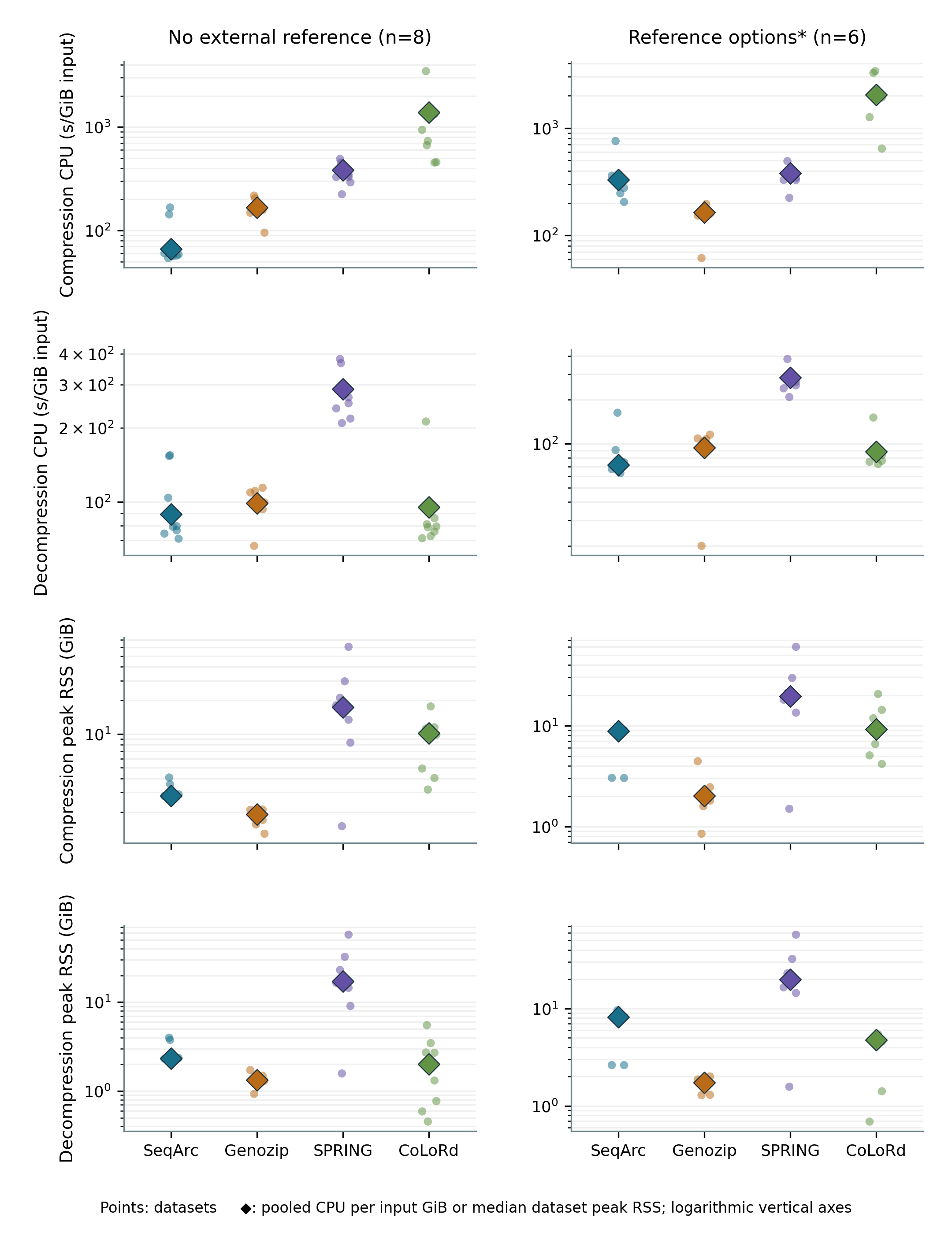

**Supplementary Figure S3. CPU cost and peak memory on long-read datasets.** The no-external-reference set contains 8 datasets. The reference-options set contains 6 datasets, with external references for SeqArc, Genozip and CoLoRd and none for SPRING. The four panels, points, pooled CPU/GiB diamonds, median peak-RSS diamonds and logarithmic axes follow Figure S1. The two columns contain different datasets.

### S6. Component observations

SeqArc’s retained file logs cover all 95 selected validated dataset-condition tests: 52 without and 43 with an external reference. These represent 91 and 74 file-level runs, respectively. The component sheet contains the 165 selected file-run records. The mode-pairs sheet links 74 file/reference pairs across 43 datasets; dataset 36 contributes its two GRCh38 files once.

For the 74 matched file pairs, reference-based coding reduced the sequence stream from 483,096,078,581 to 181,777,860,502 bytes, a 62.37% decrease. Complete archive bytes fell by 301,318,210,023. Identifier, quality and length stream sizes were unchanged within each pair. The 8,056-byte difference between sequence-stream savings and total archive savings is residual archive overhead. Three dataset-reference tests had a larger sequence stream with a reference, despite the overall reduction. The component summary separates these measurements by input group.

Across 91 reference-free files, the identifier compression ratio was 59.33 and compressed identifiers occupied 1.66% of total archive bytes. A trained arithmetic model was selected for quality scores in 26 files and BSC in 65. Reference use did not change that quality-coder choice in matched files. These observations describe complete encoded streams and selected paths; they are not isolated ablation tests of an individual design choice.

Native field reports from other tools do not use a common component definition. 85 validated SPRING file logs give Reads, Quality and ID sizes. 9 reference-free and 6 reference-based CoLoRd logs give DNA, Quality, Header, Meta and Info sizes. Genozip logs do not give comparable per-field sizes. The native-fields and availability sheets retain these labels and mark absent values as missing, not zero. Component sums can omit container or metadata bytes and must not be substituted for total archive size.

### S7. Unsuccessful tests and recorded exceptions

Thirteen selected tests did not enter the validated comparisons: 8 timeout or terminated outcomes, 3 unavailable reference indices and 2 restored output size/digest mismatches. One successful mate cannot make an incomplete paired dataset eligible. A missing-index record is not a timed compression run. The exceptions sheet links each selected status to its source row.

**Supplementary Table S4. Selected tests without a validated complete FASTQ result.**

| Dataset ID | Tool/mode | Recorded outcome |
| --- | --- | --- |
| 7 | CoLoRd reference-based | Timed out/terminated |
| 8 | Genozip reference-free | Restored byte count and digest mismatch |
| 8 | Genozip reference-based | Restored byte count and digest mismatch |
| 8 | CoLoRd reference-based | Timed out/terminated |
| 10 | Genozip reference-based | Long-running/terminated abnormal outcome |
| 12 | Genozip reference-based | Reference index unavailable; run annotated |
| 16 | SPRING reference-free | One paired-end mate timed out; test incomplete |
| 16 | Genozip reference-based | Timed out/terminated |
| 17 | Genozip reference-based | Reference index unavailable; run annotated |
| 30 | SPRING reference-free | One paired-end mate timed out; test incomplete |
| 33 | SPRING reference-free | One paired-end mate timed out; test incomplete |
| 45 | Genozip reference-based | Reference index unavailable; run annotated |
| 50, UHGG | Genozip reference-based | Timed out/terminated |

The final limit of 14,400 seconds applies to each file separately in both compression and decompression. The retained CoLoRd reference test for dataset 7 timed out under an earlier 3,600-second limit. For reference-based Genozip on dataset 10, one mate was manually terminated after 22,323.87 seconds and the other timed out at 14,400 seconds. The selected final status is in the active result record, while its specific command and timeout evidence remain in an archived attempt; the runs sheet links both without treating the earlier record as a replicate. The other retained timeout outcomes used the 14,400-second limit. All observed timeouts in this selected inventory occurred during compression. No hypothetical completion time or compressed size is assigned to these tests.

### Data and software access

The [SeqArc project repository](https://github.com/BGIResearch/SeqArc) contains the dataset catalogue, public input URLs, preparation information, complete benchmark results, recorded commands and execution logs. The [v4.0.0 release](https://github.com/BGIResearch/SeqArc/releases/tag/v4.0.0) provides Linux SeqArcDecompress and SeqArcIndex binaries, 10 complete example .arc archives and checksums; the repository explains how to download the pinned public references and validate restored FASTQ. The compression program is available by [trial application](https://tools.dcs.cloud/). The accompanying supplementary workbook is a manuscript companion; the public repository also provides its source tables and results workbook.
